# Maternal reproductive age is associated with differences in offspring physiological plasticity

**DOI:** 10.64898/2026.12.03.771088

**Authors:** Francisco Ruiz-Raya, Pat Monaghan, Neil B. Metcalfe

## Abstract

Offspring produced at different points in a mother’s reproductive life may differ in their physiological responses to environmental change as a consequence of age-related changes in maternal state. However, whether maternal reproductive age affects offspring physiological plasticity remains poorly understood. We tested this in the annual three-spined stickleback (*Gasterosteus aculeatus*), in which females produce successive clutches within one breeding season. Using in vitro fertilisation, we compared offspring from the first and third clutches of the same females. At seven months post fertilization, offspring were kept at 12°C or exposed to 21°C for two weeks, after which we measured oxygen consumption by muscle mitochondria. We predicted that later-clutch offspring would show reduced mitochondrial responsiveness to warming. Third clutches were larger and had heavier eggs than first clutches, indicating a shift in maternal reproductive allocation across the season. Third-clutch offspring had more tightly coupled mitochondrial respiration, meaning a greater proportion of consumed oxygen supported ATP production rather than offsetting proton leak. However, first-clutch offspring showed greater thermal acclimation potential: exposure to 21°C led to lower rates of both ATP-linked respiration and proton leak. In contrast, third-clutch offspring showed no detectable adjustment to temperature in either component. Thus, offspring produced late in life showed reduced acclimation ability, highlighting maternal reproductive age as a potential source of variation in offspring plasticity.

## INTRODUCTION

Physiological plasticity is an important determinant of how organisms respond to environmental variability, and differences among individuals in how flexible they are could influence population persistence and evolutionary trajectories under environmental change (Angilletta et al., 2006; Hoffmann and Sgró, 2011; Seebacher et al., 2015). Maternal effects can influence offspring physiology, morphology, behaviour and life-history and such effects will vary with changes in maternal state due, for example, to maternal ageing, reproductive investment and seasonal changes in the environment (Kim and Morales, 2025; Uller, 2019). Importantly, such effects need not act only on the mean values of offspring traits: they can potentially alter phenotypic plasticity, changing how offspring respond to subsequent environmental variation (Hall et al., 2023; Hoffman et al., 2023). Yet evidence that maternal state shapes offspring physiological plasticity remains limited.

In species that reproduce multiple times within a breeding season, maternal endocrine state, nutrient reserves and/or body condition can change progressively across the successive breeding events (Hall et al., 2020; Rey et al., 2017; Ruiz-Raya et al., 2026). Such changes may be particularly consequential in annual breeders, in which reproduction is concentrated within a single season and females have limited opportunity to recover between reproductive attempts. Consequently, successive clutches may be produced under progressively changing maternal conditions and cumulative reproductive investment, potentially alongside reproductive senescence or terminal investment late in the breeding season (Creighton et al., 2009; Poizat et al., 1999). Because eggs receive maternal nutrients, hormones, transcripts and organelles, investment in offspring produced late in the breeding season (and late in reproductive life) may differ quantitatively and qualitatively from investment in earlier-produced offspring, even under constant environmental conditions (Blount et al., 2016; Kim et al., 2017; Magierecka et al., 2022). Although the timing of reproduction within a season is known to affect offspring traits and can interact with maternal environmental conditions to generate transgenerational effects (Magierecka et al., 2022), it remains unclear whether changes in maternal state across successive reproductive events also shape offspring physiological plasticity. In particular, it remains unknown whether offspring produced at different stages of a mother’s reproductive life differ in both their physiological phenotype and their response to subsequent environmental change.

This is particularly relevant to ectotherms, whose physiological performance is strongly influenced by environmental temperatures and whose persistence under fluctuating thermal conditions therefore depends on physiological acclimation (Seebacher et al., 2015). Mitochondria provide a mechanistically informative system to examine such effects. Mitochondrial respiration can be partitioned into oxygen consumption supporting ATP production through oxidative phosphorylation (OXPHOS respiration) and oxygen consumption that offsets proton leak across the inner mitochondrial membrane (LEAK respiration), which is not coupled to ATP synthesis. Mitochondrial function is highly sensitive to temperature and contributes to thermal acclimation in ectotherms (Camus et al., 2017; Iftikar and Hickey, 2013; Pörtner, 2001); changes in temperature affect the respiratory capacity, proton leak and efficiency of ectotherm mitochondria, with consequences for aerobic energy production and thermal performance (Chung et al., 2017; Fangue et al., 2009; Pichaud et al., 2019). Mitochondrial function therefore provides an informative physiological system for examining both the phenotype established during offspring development and its subsequent responsiveness to environmental temperature.

Although genetic background, developmental environment and body condition are recognised influences on mitochondrial function (Hoekstra et al., 2018; Morava et al., 2019; Picard and Hirano, 2016), the contribution of maternally derived egg components to variation in offspring mitochondrial phenotype has received comparatively little attention. Eggs contain mitochondria, mtDNA and maternally derived transcripts, alongside hormones and nutrients that can influence early developmental processes and subsequent offspring physiology (Harry and Zakas, 2023; Kim et al., 2022; Ma et al., 2019). Importantly, these egg components can vary with maternal state. In three-spined sticklebacks, for example, mtDNA abundance in eggs increases towards the end of the breeding season and is associated with offspring growth and survival (Kim et al., 2022). Maternal age can also alter the allocation of DNA-repair-related transcripts to eggs, suggesting that reproductive progression may change the molecular composition of eggs through which maternal effects are mediated (Kim et al., 2023). Such variation in egg composition could therefore provide pathways through which maternal reproductive stage influences offspring mitochondrial phenotype and its response to environmental temperature.

The three-spined stickleback (*Gasterosteus aculeatus*) provides a useful model in which to investigate these effects. Many freshwater populations are annual, with individuals reproducing repeatedly within a single breeding season and rarely surviving to a second year (Baker et al., 2008; Baker et al., 2015; Lee et al., 2012). Females produce successive clutches throughout the season, allowing maternal reproductive allocation and egg composition to change across reproductive events. Indeed, clutch characteristics vary across the breeding season (Magierecka et al., 2022), mtDNA abundance in eggs increases towards the end of the season (Kim et al., 2022), and female mitochondrial thermal acclimation capacity declines as the season progresses (Ruiz-Raya et al., 2026). Together, these findings indicate that reproductive progression is accompanied by changes in maternal physiology and egg composition, potentially shaping the mitochondrial phenotype of successive offspring cohorts. However, whether such changes also translate into differences in offspring mitochondrial thermal responsiveness remains unknown.

Here, we tested whether physiological thermal responsiveness differed between early- and late-produced offspring from the same females within a single breeding season. We first characterised reproductive allocation by comparing maternal body condition, clutch size and mean egg mass between each female’s first and third clutches. Eggs from these clutches were fertilised in vitro under standardised conditions, and offspring were reared at a common temperature to minimise direct effects of developmental thermal environment. Juveniles were then exposed to contrasting thermal treatments before we quantified mitochondrial oxidative phosphorylation capacity (OXPHOS), non-ATP-producing respiration (LEAK) and oxidative control efficiency (OxCE, defined as the proportion of oxygen consumption contributing to OXPHOS; Koch et al., 2021) using high-resolution respirometry. We predicted that late-produced offspring would show reduced mitochondrial responsiveness to experimental warming compared with early-produced offspring, reflecting the seasonal decline in mitochondrial thermal acclimation capacity previously observed in adult females (Ruiz-Raya et al., 2026). Specifically, we expected warming to alter mitochondrial respiration in first-clutch offspring, whereas responses would be weaker or absent in third-clutch offspring.

## 2. MATERIALS AND METHODS

### 2.1. Fish collection and husbandry

Pre-reproductive adult three-spined sticklebacks (*Gasterosteus aculeatus*) were collected in late February 2024 from the River Kelvin, Glasgow, UK (55°52’29.1”N, 4°16’48.5”W), using dip nets and minnow traps. At collection, fish had not yet reached reproductive maturity. Stream populations of three-spined sticklebacks at mid-latitudes (50–60° N), such as our study population, generally reproduce for 3.5–4 months during spring and summer (April–August) (Ishikawa and Kitano, 2020). Following capture, fish (N = 200) were transported to the laboratory and housed in groups in 80-L tanks with shelters and recirculating UV-sterilised water maintained at 12 °C (the approximate early-season river water temperature in Scotland; Scottish Government, 2025) under a 12 light : 12 dark photoperiods. Fish were fed twice daily with commercial pellet food.

### 2.2. F0 breeding

Males in the F0 (parental) stock population that expressed nuptial coloration (red throat and blue eyes; Wootton, 1976) were placed individually in 10 litre plastic tanks. This pool of mature males was later used to fertilise clutches produced by the experimental F0 females; only males that expressed nuptial coloration were used, and the pool was continually topped up with new mature males from the stock population. From early April, F0 females were assessed visually each day for signs of readiness to spawn (expanded abdomen and dilated anal papilla; Wootton, 1976); any such females were used for in-vitro fertilization immediately. To facilitate individual identification across successive spawning events, females were housed in 10 l tanks in groups of three individuals that differed clearly in body size, allowing them to be distinguished visually. Twenty F0 females were selected and monitored throughout the breeding season. Of these, 19 produced a first clutch, 14 subsequently produced a second clutch, and 10 produced a third clutch. Only females that produced three clutches were used in the present experiment, resulting in a final retained sample of 10 paired first and third clutches. The interval between the first and third clutches was 21.2 ± 4.2 days (mean ± SD; range: 15–27 days), providing the basis for adjusting the timing of thermal exposure between the two offspring cohorts (see Section 2.3).

In vitro fertilisation (IVF) of clutches followed an established protocol (Barber et al., 2000; Magierecka et al., 2022). For each IVF batch, two sexually mature males expressing red nuptial coloration and two fully gravid females were selected. Males were euthanised using an overdose of benzocaine anaesthetic, and testes were dissected and placed in Eppendorf tubes with 1 mL of non-activating solution (Fauvel et al., 1999; Mehlis and Bakker, 2014). Testes were gently homogenised using a disposable tissue grinder to release sperm into the solution. Egg clutches were stripped onto sterile Petri dishes by applying gentle abdominal pressure to anaesthetised females. Clutch size was determined by counting all eggs produced by each female, and mean egg mass was calculated by dividing the total mass of the clutch by the number of eggs. Each clutch was divided into two subsamples of 20–40 eggs, which were transferred to separate Petri dishes and fertilised independently using sperm from the two different males. For fertilisation, 500 μL of sperm suspension were added to each split clutch using a pipette and then mixed thoroughly. For each female, the first and third clutches were fertilised using different males. The ages of all males used for fertilisation were unknown.

Following stripping, females were returned to their home tanks. Fertilised eggs were left to stand for 30 min before each subsample of eggs was transferred to its own rearing tank. This retained the identity of the two paternal families, which shared the same mother but had different fathers. This split-clutch procedure was used to reduce the risk of losing a female’s offspring through fertilisation failure by an individual male. However, only one of the two paternal families from each clutch was retained for the thermal manipulation experiment; offspring from the two families were not combined. Eggs were maintained under common-garden conditions at 12 °C until hatching. The F1 offspring (which formed the population used in the experiment reported here) were reared under identical common-garden conditions at 12 °C until the start of the thermal manipulation experiment at 210 days post fertilization (dpf).

### 2.3. F1 thermal manipulation

The experiment was designed to investigate whether maternal reproductive age influenced offspring mitochondrial phenotype and their capacity for mitochondrial thermal acclimation. Specifically, we tested whether exposure to contrasting thermal environments altered mitochondrial function and whether these responses differed between offspring from first and third clutches. Clutch order (first versus third clutch from a female) was used as a proxy for maternal reproductive age. Thermal exposure was initiated at cohort-specific times, with first-clutch offspring exposed approximately 21 Julian days earlier than third-clutch offspring, which ensured that offspring from both clutch categories were the same age (210 dpf) when the temperature manipulation began. Offspring survival to 210 dpf did not differ significantly between first and third clutches (χ^2^ = 0.11, *p* = 0.739).

At 210 dpf, six offspring from the first clutch of each of the 10 F0 females and six offspring from her third clutch were randomly selected for use in the experiment. Within each clutch, three offspring were randomly assigned to each of two temperature treatments: a control treatment, in which temperature was maintained at 12±0.5 °C, and a warm treatment, in which temperature was increased to 21±0.5 °C. The temperature of tanks assigned to the warm treatment was increased from 12°C to 21°C over approximately 3–4.5 h, using programmable heaters (2–3°C h^−1^). The temperature of 21 °C reflects warm summer conditions commonly experienced by shallow freshwater systems in Scotland (Scottish Government, 2025) and is therefore within the thermal range encountered by the source stickleback population. Adult three-spined sticklebacks have a critical thermal maximum (CTmax) of approximately 33°C (Cowan et al., 2023), so 21°C is a warm, ecologically relevant temperature well below the species’ upper thermal limit. Once the temperature of 21°C had been reached, juveniles remained in their assigned thermal treatment without imposed diel temperature fluctuations for a further 14 days before tissue sampling. This duration shown to be sufficient for mitochondrial thermal acclimation in this species (Ruiz-Raya et al. submitted).

The final experimental design consisted of 10 females × 2 clutch orders × 2 temperature treatments × 3 offspring, yielding a total sample of 120 juveniles. Each temperature treatment was replicated across three 75-L experimental tanks, for a total of six tanks. To maintain family and clutch identity, offspring assigned to the same temperature treatment from a given female and clutch were housed together in their own perforated plastic basket (30 cm diameter) within the larger experimental tank, with a maximum of five baskets per tank. All tanks were housed in the same room, with a constant photoperiod (12 L : 12 D).

### 2.4. Tissue sampling and mitochondrial function measurements

After the temperature trial, fish were euthanised (with a benzocaine overdose) for measurements of mitochondrial function. Each culled individual was blotted dry, and its mass recorded (to 0.001 g). The total length (including the caudal fin) of each fish was measured (to 0.1 mm) using vernier callipers. Mitochondria were isolated from muscle tissue following the protocol described by (Ruiz-Raya et al., 2026). Briefly, immediately after death, muscle samples from the myotome were collected and placed on ice in isolation buffer. Muscle samples were minced and gently homogenised using a Teflon-on-glass homogenizer with six strokes at 100 rpm. The resulting homogenate was centrifuged at 1000 g (10 min). The supernatant was then centrifuged at 8700 g (10 min), and the resulting pellets were resuspended in 1000 µl of storage buffer. Part of the mitochondrial preparation was kept on ice for immediate measurement of mitochondrial function, and the rest was stored at −80 °C for later enzymatic (citrate synthase) analysis.

Mitochondrial function (OXPHOS and LEAK respiration) was assessed in isolated mitochondria at a common assay temperature of 21°C using high-resolution respirometry on Oxygraph-2k systems (Oroboros Instruments, Innsbruck, Austria). This common assay temperature allowed us to compare mitochondrial respiratory traits between fish previously maintained at 12°C and those exposed to 21°C for 14 days, thereby assessing whether prior thermal exposure to 21°C produced changes in mitochondrial function. Isolated mitochondrial samples were introduced into the respirometry chamber, and oxygen consumption was determined by monitoring the rate of oxygen decline in the sealed chamber after the addition of substrates. Oxygen consumption in the presence of pyruvate, malate, glutamate and succinate represents the maximum rate of OXPHOS, which can be used as a proxy for the capacity for mitochondrial ATP production. LEAK respiration is the oxygen consumption that is used to offset proton leak across the inner mitochondrial membrane rather than to generate ATP. Outer mitochondrial membrane integrity was assessed from the increase in respiration following the addition of exogenous cytochrome. Respiration rates were normalised to citrate synthase activity as an index of mitochondrial content, allowing comparisons of respiration relative to estimated mitochondrial abundance (Larsen et al., 2012; McLaughlin et al., 2020).

Mitochondrial OxCE (sometimes also referred to as OXPHOS coupling or control efficiency) was calculated as: OxCE = 1 − (LEAK/OXPHOS), ranging from a hypothetical minimum of 0 (all respiration due to offsetting the proton leak, indicating no ATP production despite substrate availability) to maximum of 1 (no leak; all oxygen consumption dedicated to ATP synthesis). Thus, respiration rates indicate potential mitochondrial respiratory capacity, whereas OxCE indicates the relative allocation of oxygen consumption to ATP-linked respiration rather than to offset the leak of protons (Koch et al., 2021).

### 2.5. Statistical analyses

All statistical analyses were performed in R (R Core Team, 2022). Maternal reproductive traits (clutch size, egg mass, and body condition index) were analysed at the female level using one observation per female per clutch (N = 20 female-clutch combinations, 10 females). Clutch size was modelled using a generalised linear mixed model (GLMM) with a negative binomial distribution (nbinom2) and log link, fitted with the *glmmTMB* package (Brooks et al., 2017), with clutch (first vs third) as a fixed effect and female ID as a random intercept to account for the repeated-measures structure. Egg mass was analysed using a linear mixed-effects model (LMM) fitted with the *nlme* package (Pinheiro et al., 2014), with clutch as a fixed effect and female as a random intercept. Maternal body condition index (BCI) at reproduction was calculated as the residuals from an OLS regression of log(mass) against log(body total length), and then modelled using an LMM with clutch as a fixed effect and female ID as a random intercept.

Mitochondrial respiratory traits (OXPHOS, LEAK, and OxCE) were analysed at the level of individual offspring. OXPHOS and LEAK respiration were analysed using LMMs with a Gaussian distribution and identity link, fitted with the *glmmTMB* package. Models included temperature treatment (control vs warm), clutch (first vs third), and their interaction as fixed effects. Female ID was included as a random intercept because clutch order was compared within females and offspring from the same female share a common maternal origin. Experimental tank ID was also included as a random intercept to account for shared environmental variation among offspring exposed to the same thermal treatment. Respirometry chamber ID was evaluated as an additional technical random effect in sensitivity analyses, but its inclusion did not alter parameter estimates or statistical inference.

OxCE, which represents mitochondrial oxidative control efficiency as a continuous proportion bounded between 0 and 1, was analysed using a mixed-effects model with a beta distribution and logit link fitted with the *glmmTMB* package, with the same fixed-effect and random-effect structure. Normality, homoscedasticity and singularity were evaluated where appropriate using the *performance* package (Lüdecke et al., 2019). For models with singular fits, variance parameters were regularised using weakly informative gamma priors implemented in *glmmTMB* (Chung et al., 2013). Fixed effects were tested using Type II Wald chi-square tests implemented through the Anova function in the *car* package (Fox and Weisberg, 2019). Pairwise contrasts within significant interactions were obtained using the *emmeans* package (Lenth, 2023).

## 3. RESULTS

### 3.1. Changes in clutch traits and maternal condition

Third clutches were significantly larger clutches than first clutches from the same females (GLMM: z = 2.30; *p* = 0.021; Figure 1A), containing approximately 23% more eggs on average. Third-clutch eggs were also significantly heavier than first-clutch eggs (LMM: t = 3.62; *p* = 0.006; Figure 1B), with mean egg mass being 0.34 mg greater in third clutches than in first clutches. Maternal body condition index did not differ between first and third clutches (LMM: t = −0.23; *p* = 0.825; Figure 1C).

**Figure 1.**
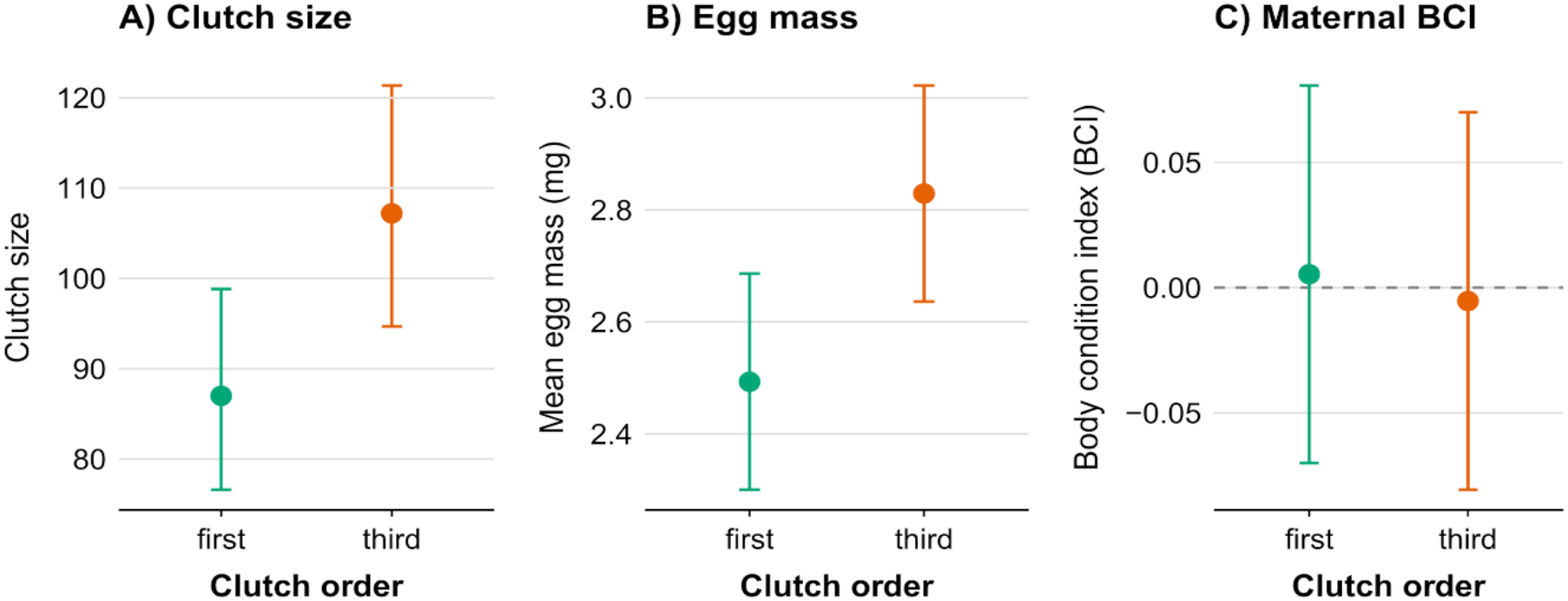
Maternal reproductive traits in relation to clutch number. Panels show (A) clutch size, (B) mean egg mass (mg), and (C) maternal body condition index (BCI), compared between first and third clutches from the same females. Points show estimated marginal means ± 95% confidence intervals. The dashed horizontal line in (C) indicates BCI = 0 (population mean condition).

### 3.2. Clutch-order differences in offspring mitochondrial thermal responsiveness

The mitochondrial response to warm acclimation differed between first- and third-clutch offspring. For OXPHOS, there was a significant temperature treatment × clutch interaction (χ^2^ = 5.15; df = 1; *p* = 0.023; Figure 2A). First-clutch offspring showed evidence of mitochondrial acclimation, with warm-treated fish exhibiting lower OXPHOS respiration than controls when both were measured at 21°C (estimate = 0.40; SE = 0.11; t = 3.62; *p* < 0.001; Figure 2A). In contrast, third-clutch offspring showed no detectable difference in OXPHOS between control and warm treatments (estimate = 0.04; SE = 0.11; t = 0.40; *p* = 0.693). Comparisons between clutch orders within each temperature treatment revealed no detectable difference in OXPHOS between first- and third-clutch offspring under control conditions (estimate = 0.08; SE = 0.11; t = 0.78; *p* = 0.438). However, third-clutch offspring from the warm treatment had higher OXPHOS than first-clutch offspring exposed to the same treatment (estimate = −0.26; SE = 0.11; t = −2.42; *p* = 0.017).

**Figure 2.**
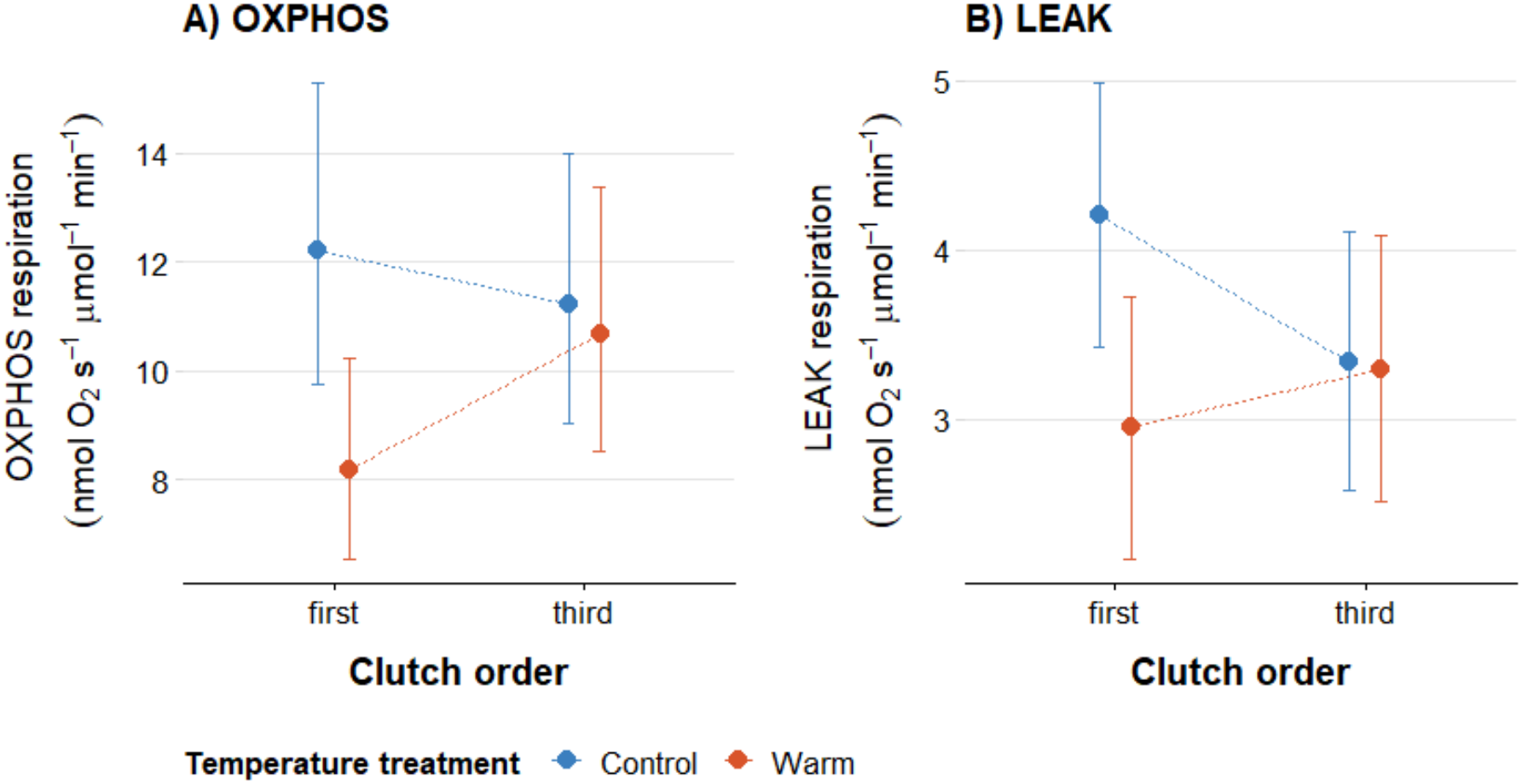
Mitochondrial respiration rates, measured at 21°C, in relation to clutch order and temperature treatment group in three-spined stickleback offspring. Panels show (A) OXPHOS and (B) LEAK respiration in offspring from first and third clutches acclimated to 12°C (control treatment) or 21°C (warm treatment). Points show model-estimated marginal means ± 95% confidence intervals. Dashed lines connect means within each temperature treatment across clutch number and are shown for visual guidance only.

We observed a similar pattern for LEAK respiration, for which the temperature treatment × clutch interaction was also significant (χ^2^ = 5.21; df = 1; *p* = 0.022; Figure 2B). First-clutch offspring from the warm treatment showed lower LEAK respiration than controls (estimate = 1.26; SE = 0.46; t = 2.72; *p* = 0.008; Figure 2B), whereas third-clutch offspring showed no detectable difference in LEAK respiration between temperature treatment groups (estimate = 0.04; SE = 0.46; t = 0.09; *p* = 0.928). Under control conditions, first-clutch offspring had higher values than third-clutch offspring (estimate = 0.87; SE = 0.37; t = 2.32; *p* = 0.022), whereas no detectable difference between clutch orders was found in fish from the warm treatment (estimate = −0.35; SE = 0.38; t = −0.92; *p* = 0.362).

### 3.3. Clutch-order differences in offspring mitochondrial coupling efficiency

Mitochondrial coupling efficiency differed significantly between clutches, with third-clutch offspring showing higher OxCE than first-clutch offspring (GLMM: χ^2^ = 9.51; df = 1; *p* = 0.002; Figure 3). Neither temperature treatment (χ^2^ = 0.08; df = 1; *p* = 0.779) nor the temperature treatment × clutch interaction (χ^2^ = 0.17; df = 1; *p* = 0.682) affected OxCE, indicating that the clutch effect was consistent across thermal treatments.

**Figure 3.**
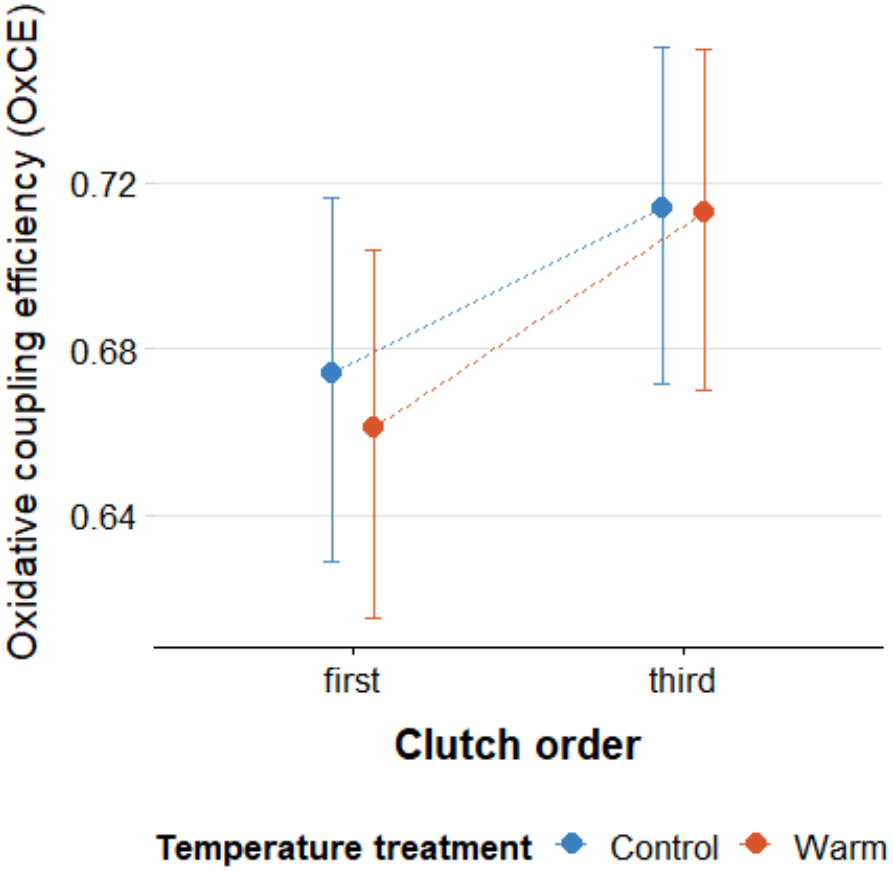
Mitochondrial coupling efficiency (OxCE) in relation to clutch order and temperature treatment group in three-spined stickleback offspring. Fish had been acclimated to either 12°C (control treatment) or 21°C (warm treatment), and mitochondrial function was then measured at 21°C. Points show model-estimated marginal means ± 95% confidence intervals. Dashed lines connect means within each temperature treatment across clutch number and are shown for visual guidance only.

## 4. DISCUSSION

In this study, we show that offspring produced by the same female at different stages of a breeding season differ in both baseline mitochondrial phenotype and mitochondrial thermal plasticity. Third-clutch offspring exhibited higher coupling efficiency but no detectable adjustment of mitochondrial respiration following warm exposure, whereas first-clutch offspring reduced both OXPHOS and LEAK respiration in response to warm conditions. These findings indicate that maternal reproductive age is associated with variation in offspring mitochondrial thermal responsiveness, identifying a potentially overlooked source of variation in physiological plasticity.

### 4.1. Clutch-order differences in mitochondrial thermal plasticity

The significant clutch order × temperature treatment interactions for both OXPHOS and LEAK respiration suggests reduced mitochondrial thermal responsiveness in offspring produced later in the breeding season, although responses in mitochondrial traits not measured here, over different time courses, or below the detection limit of our design cannot be excluded. Importantly, reduced thermal plasticity in late-produced offspring parallels the seasonal decline in mitochondrial plasticity previously reported in adult females from the same population (Ruiz-Raya et al., 2026), in which early-season females showed stronger mitochondrial remodelling following warm exposure than late-season females. Our findings extend this seasonal pattern to the next generation. Because offspring from different clutches were produced by the same females and reared under common post-hatching conditions, the observed differences are consistent with pre-hatching parental effects. Such effects could arise through differences in egg composition or maternal physiological state, but our design does not identify the underlying mechanism. Although the within-female comparison controls for differences among mothers, first- and third-clutch eggs were fertilised by different males. Because each male was used in a single IVF batch, the observed differences cannot be attributed to prior reproductive effort by males; however, other paternal characteristics (including reproductive senescence) could have differed between fertilisations and cannot be excluded as contributors. Survival to the juvenile stage did not differ detectably between first- and third-clutch offspring, making differential post-hatching survival an unlikely explanation for the observed differences. Nevertheless, we cannot completely exclude the possibility that differences arising earlier in development, such as variation in hatching success, contributed to variation between clutch origins.

### 4.2. Maternal reproductive age and offspring physiological variation

In species that breed repeatedly within a season, females can adjust their investment across successive breeding attempts (Hall et al., 2020; Kim et al., 2017; Magierecka et al., 2022), and offspring phenotype can vary with breeding timing (Magierecka et al., 2022; Nichols et al., 2019). In our study, maternal body condition did not change detectably across the season, yet third clutches were larger and comprised heavier eggs, as previously reported for this species (Magierecka et al., 2022). Egg mass, however, provides no information on egg composition. Clutch-order differences in offspring mitochondrial phenotype could stem from variation in yolk lipids, maternal hormones, or the mitochondria transmitted through the oocyte. Evidence from this species supports the last of these: stickleback oocyte mitochondrial-DNA (mtDNA) content increases over the breeding season and predicts offspring growth and survival (Kim et al., 2022). Because mtDNA content measures abundance rather than function, it is an indirect proxy of mitochondrial provisioning, as it may also reflect differences in mtDNA integrity or the proportion of damaged mitochondrial genomes (Cossin-Sevrin et al., 2022; Picard, 2021; Woods et al., 2018).

Oxidative control efficiency was higher in third-clutch offspring and was unaffected by thermal treatment, suggesting that it is less responsive to short-term thermal exposure than respiration rates. The combination of higher coupling efficiency and reduced thermal plasticity in third-clutch offspring raises the possibility that mitochondrial efficiency and flexibility are related, although they could also represent independent consequences of maternal reproductive age. Higher coupling efficiency should not, however, be interpreted as improving organismal performance, as it may be beneficial under certain energetic conditions but may also involve trade-offs, including reduced heat production and potentially increased production of reactive oxygen species (ROS) (Salin et al., 2015). Similarly, the absence of a detectable change in mitochondrial respiration following warming in third-clutch offspring does not necessarily indicate an inability to cope with higher temperatures. This may reflect reduced mitochondrial plasticity or, alternatively, greater stability of mitochondrial function across the experimental temperatures. Whether higher coupling efficiency and reduced respiratory plasticity constitute an energetic advantage, a developmental constraint or a neutral difference in mitochondrial phenotype cannot be resolved without studies that link coupling efficiency to whole-animal performance, energy expenditure, oxidative stress and growth.

### 4.3. Broader ecological implications

More broadly, our results indicate that offspring produced by the same female within a single breeding season are not necessarily physiologically equivalent. Importantly, offspring from later clutches, which had received greater maternal investment in terms of egg mass, showed reduced mitochondrial thermal responsiveness. This extends the maternal-effects literature by identifying repeated reproductive investment within a season as a potential source of variation in offspring physiological plasticity (Hoffman et al., 2023; Kim and Morales, 2025; Uller, 2019). Such variation among offspring cohorts could be ecologically important when offspring encounter fluctuating or changing thermal conditions after hatching. Climate warming can alter both reproductive phenology and the thermal environments encountered by offspring. The timing of offspring production may therefore influence the distribution of physiological phenotypes within populations and potentially their resilience to subsequent thermal variation.

In conclusion, offspring produced at different points in their mother’s breeding season differed not only in mitochondrial coupling efficiency but also in the responsiveness of mitochondrial function to warming. These findings suggest that maternal reproductive age is associated with variation in offspring mitochondrial phenotype and thermal plasticity. They also caution against treating the offspring of a single female as physiologically equivalent: later-produced offspring may enter the environment with different mitochondrial phenotypes, and potentially different capacities to adjust to thermal change, even when reared under common conditions. Whether the higher coupling efficiency and reduced acclimation capacity of late-season offspring are beneficial, neutral or constraining will depend on the thermal environments offspring encounter and on how these mitochondrial differences translate into organismal performance and fitness (Bestion et al., 2022; Lind et al., 2020; Marshall and Uller, 2007). Nonetheless, our results identify maternal reproductive age as a potentially important, and previously underappreciated, source of variation in offspring physiological plasticity, with implications for how populations may respond to changing temperatures.

## Ethics

All animal husbandry and subsequent experiments were undertaken under UK Home Office project licence PP6899400.

## Data accessibility

Datasets generated during this study are available from the corresponding author on reasonable request.

## Authors’ contributions

F.R.-R.: conceptualization, data curation, formal analysis, funding acquisition, investigation, methodology, project administration, software, visualization, writing—original draft; P.M.: conceptualization, funding acquisition, methodology, project administration, resources, supervision, writing—review and editing; N.B.M.: conceptualization, funding acquisition, methodology, project administration, resources, supervision, writing— review and editing. All authors gave final approval for publication and agreed to be held accountable for the work performed therein.

## Acknowledgements

We thank the members of Biological Services at the University of Glasgow, particularly Ross Phillips and Catherine Law, for their assistance with experimental setup and fish husbandry. We are also grateful to Darryl McLennan for help with fish collection and husbandry.

